# Transcript-informed traits to inform diverse phytoplankton ecological responses

**DOI:** 10.64898/2026.12.23.776196

**Authors:** Arianna I. Krinos, Margaret Mars Brisbin, Mara A. Freilich

## Abstract

**Background:** Tolerance to nutrient limitation is among the most important traits that determine the ecological function of marine phytoplankton. Classically, this trait is ascribed to broad functional or taxonomic groups based on labor-intensive laboratory studies, which account for functional differences in a way not fully representative of field conditions, or using generic relationships per type (e.g., allometry, where traits are a function of body size). Here, we propose and demonstrate a novel approach that leverages community gene expression (metatranscriptomic) data to parameterize ecosystem models in a biologically-rigorous and taxonomically-resolved way.

**Results:** We use transporter gene expression–a critical link between cells and their environment via resource import–for this parameterization. We extract low- and high-affinity transporter genes for phosphate and high-affinity transporter genes alongside nitrate reductase–which becomes active once severe nitrate limitation is alleviated–for nitrate from a variety of phytoplankton taxa with contrasting seasonalities. Using a coastal timeseries with just three years of metatranscriptomic observations, we show how gene abundance relationships alone can be used to predict a key nutrient efficiency parameter. We use the resulting half-saturation values to parameterize a niche model which predicts phytoplankton habitat over more than 20 years of nutrient concentrations more effectively than allometric scaling.

**Conclusions:** Our approach uses emergent empirical functional groups to represent phytoplankton with different tolerances to nutrients in ecological models, and makes predictions of ecosystem change responses more data-informed and diversity-constrained. Our results also highlight the importance of precision in this parameter for prediction outcomes.

## 1 Background

Phytoplankton are critical contributors to global marine ecological health and the maintenance of biogeochemical cycles. Coastal ecosystems are hotspots of primary productivity and carbon burial (Cloern, Foster, and Kleckner, 2014). Phytoplankton can act as rapid bloom formers that quickly assimilate carbon biomass to fuel highly productive coastal ecosystems (Bowler, Vardi, and Allen, 2010) at a rate constrained by nutrient stoichiometry. In coastal environments, highly variable phytoplankton phenology and seasonality is in large part driven by nutrient availability. Some taxa, like diatoms, are generally considered to thrive only under high nutrient availability and take advantage of turbulent mixing conditions with high growth rates (though they can persist under nutrient limitation (Benoiston et al., 2017)), while others, like many dinoflagellate taxa, may thrive under lower nutrient — oligotrophic — conditions (Glibert, 2016). Studying the present and future resilience of phytoplankton to nutrient stressors in coastal ecosystems and the global ocean is paramount to understanding marine ecosystem health and predicting future impacts of e.g., increasing nutrient limitation (Ban, Hu, and Li, 2022). Significant research attention has been focused on ecological models that can predict coastal carbon export, but defining models that capture phytoplankton community composition presents new opportunities, particularly as functional definitions of phytoplankton communities evolve (Henson et al., 2021; Kramer et al., 2024). Determining the biological parameters to use in models remains a significant challenge, with parameters often selected ad hoc or based on an under-determined parameter fitting problem, limiting predictive skill, particularly in changing environments (Kristensen, Flindt, and Quintana, 2025; Ren et al., 2026; Lopes, Kucera, and Mix, 2015).

Diverse phytoplankton nutrient uptake strategies are encoded in inherited genetic capabilities including a diversity of nutrient transporters (the proteins that are responsible for the movement of specific nutrients into the cell from the environment (Pasciak and Gavis, 1974; Hildebrand and Dahlin, 2000)) and nutrient utilization genes. Transporters are key cellular infrastructure for nutrient use in phytoplankton, and genes for the expression of nutrient transporters are critical indicators of nutrient stress (Hildebrand and Dahlin, 2000; Lin, Litaker, and Sunda, 2016). Nutrient transporters have specific affinities for nutrients: higher affinity transporters will bind nutrients more tightly and enable growth at low resource concentrations (Lin, Litaker, and Sunda, 2016). In contrast, low-affinity transporters perform better when resources are abundant but may not be as metabolically costly to produce (Montaño-Gutierrez, Correia, and Swain, 2022; Bosdriesz et al., 2018). Differences in the affinity of particular available transporters creates tradeoffs observable on ecological timescales. Two relevant examples are the “rate-affinity tradeoff”, whereby transporters with high nutrient affinity adapted for low nutrients will more quickly saturate, leading to a lower rate of efficiency when nutrients are plentiful (Montaño-Gutierrez, Correia, and Swain, 2022), and the concept of maladaptive expression, wherein expensive high affinity transporters are no longer needed, but may continue to be made or maintained at higher concentrations, which would result in physiological penalties (Levy et al., 2011). Changing investment in nutrient transporters is directly linked to capacity to withstand nutrient limitation (Montaño-Gutierrez, Correia, and Swain, 2022). Other genes can also be implicated in nutrient sensitivity, including nitrate reductase, a gene for the enzyme used to convert nitrate to more usable forms when nitrate is sufficiently available. The idea of using molecular data as an indicator of shifting investment or the onset of nutrient stress has been explored in the proteomics literature (Saito et al., 2014; McCain et al., 2026; McCain et al., 2025), but has been underexplored with gene expression data.

Microbial metatranscriptomics offers insight into ecological metabolic investment rather than solely static genomic gene frequencies–which are most relevant on evolutionary, rather than ecological, timescales–resulting in novel perspectives on microbial community assembly and function. Simultaneous measurement of the transcriptional activity of the entire community of diverse taxa at once is a key advantage of metatranscriptomics. The dataset richness of metatranscriptomics promises opportunities to leverage particular genes and taxa to establish predictive relationships between gene abundance and organismal function, but predictive metatranscriptomics has largely not yet been realized. The field of microbial ecology critically needs currency converters between genes (including gene copy number in the genome, expression frequency in the transcriptome, and the physical abundance of protein products of encoded genes) and the model parameters used to project the abundance and diversity of populations and communities (Levine et al., 2025). Models draw direct connections between present and future global climate and biogeochemistry, including the cycling of nutrients and carbon. Bridging the gap between metatranscriptomes and models promises to deploy understanding of microbial diversity towards biogeochemical predictions.

Here, we show that quantitative relationships from metatranscriptomes can be used directly as ecosystem model parameters, even when the underlying metatranscriptomic data are expressed as relative abundances. We create a conceptual framework that demonstrates that applying metatranscriptomes towards predicting half-saturation constants allows affinity to be factored into parameter estimations, rather than assuming that transporter density scales directly with surface area to volume ratio. Using this method is also a robust way to incorporate site-specific parameters into long-term predictions. In what follows, we first introduce the transcriptomic gene ratio method for model parameterization, compare this method to standard practice of predicting model parameters via cell size and allometric scaling relationships, and evaluate the impact of this model parameterization on predicting phytoplankton habitat in a coastal environments with changing nutrient concentrations (Reinl et al., 2026; Krinos et al., 2026). We demonstrate the promise of combined, interpretable metrics from metatranscriptomes to inform parameters used in scalable ecosystem models and the fidelity of this approach when deployed in models that estimate local phytoplankton dynamics. Our approach also underlines the value of monitoring in anticipating the effects of future environmental changes and enhancing coastal resilience. We achieve this result using an example from a dataset of repeat metatranscriptomic samples over three years.

## 2 Methods

### Identification of genes for internal gene ratios via a practical function-informed approach

In this study we develop a novel method for discovering apparent nutrient utilization parameters from environmental metatranscriptomic data via internal normalization with gene ratios. We identified four genes associated with inorganic nitrogen and phosphorus stress, annotated those genes across taxonomic groups in our dataset, and then modeled the ratio between key genes against nutrient availability. We used diatom taxonomic orders as an initial test case to identify functional gene ratios in relation to environmental resource concentration (Figure S2). Via this diatom test case, we evaluated a list of nitrogen and phosphorus-associated genes (reported in Krinos et al. (2026)) to determine which genes had significant relationships with environmental resource availability and could be used for the data-derived (apparent) half-saturation, *K_m,_*_app_, described below. We began from high-affinity transporters, which are expected to be active at low resource concentrations, and tested a suite of functionally-compatible genes for nitrogen and phosphorus function using the ratio form described in Section 2. We selected a list of diatom transporter genes based on their prior identification as high- or low-affinity transporters. Low-affinity nitrate transporters that we focused this study on are members of the Nitrate Transporter 1/Peptide Transporter Family (NPF) and are associated with KEGG ID K26554 for primary low-affinity nitrate transporter *NRT1* (Santin et al., 2021), while high-affinity transporters are associated with gene *NRT2* and KEGG ID K02575. While nitrate concentrations in the ocean are frequently below the 1 mM concentrations in which low-affinity nitrate transporters are generally known to be most efficient, past evidence has supported their use in marine ecosystems (Santin et al., 2021). Further, the half-saturation of marine phytoplankton for nitrate is expected to be in the low micromolar range (Eppley, Rogers, and McCarthy, 1969), which aligns with the concentration range that we observed in this time series. However, we observed low consistency of expression of readily identifiable low-affinity nitrate transporters in our dataset, which resulted in a low fidelity of significant fitted relationships between resource concentrations and the ratio between low- and high-affinity transporters. As a consequence, we tested several other relevant functional genes, and found that nitrate reductase was frequently recovered and increased as expected relative to the decline in high-affinity nitrate transporter abundances with increasing nitrogen species concentrations.

Ultimately, genes associated with nitrogen use (high-affinity nitrate transporters, K02575, and nitrate reductase, K10534, because low-affinity transporters were not active given the persistence of year-round low inorganic nitrogen) and phosphorus use (high-affinity, K14683, and low-affinity, K14430, transporters; low-affinity transporters were present at environmental levels of phosphate) were selected based on high rates of abundance and the highest rate of significant environmental resource concentration relationships among the genes that we tested.

### Field sampling and ancillary data collection

We derived half-saturation constants using the gene ratio approach described above applied to a previously published metatranscriptomic time series from Cape Cod Bay, MA, USA (Krinos et al., 2026) (hereafter, the “CCB dataset”). Field sampling was conducted as described in Krinos et al. (2026). In brief, data were used from the long-term monitoring executed since 1992 by the Massachusetts Water Resources Authority and the Provincetown Center for Coastal Studies (Hunt et al., 2010). We focused on the three station at which phytoplankton counts were collected using microscopy (coordinates–F01: 41.85°N, 70.45°W; F02: 41.91°N, 70.23°W; F29: 41.12°N, 70.29°W). We had significantly more access to genetic data at station F29 (23 total timepoints, compared to 2 and 3 at F01 and F02, respectively, with 3 replicates collected at most timepoints), which is located at Stellwagen Bank National Marine Sanctuary. The methods for sample collection are described in the literature and in associated technical reports (Hunt et al., 2010; Libby et al., 2006; Libby et al., 2002; Prasse et al., 2004; Costa et al., 2023; Costa, Larson, and Stamieszkin, 2013). Methods used for data used in this paper are found in Krinos et al. (2026): “Monthly hydrographic data were collected using a conductivity-temperature-depth (CTD) instrument with additional sensors for photosynthetically active radiation (PAR), chlorophyll fluorescence, and dissolved oxygen. Surface water samples were collected for phytoplankton enumeration and were fixed with alkaline Lugol’s solution (‘100 g potassium iodide, 50 g iodine, and 50 g sodium acetate each are dissolved incrementally in distilled water to a final volume of 1 L’ per Costa et al. (2023)). Dissolved inorganic nutrients were measured by filtering water samples through 0.4-*µ*m pore size membrane filters and freezing the sample. Colorimetric analysis was used to determine concentrations of nitrate, nitrite, and ortho-phosphate according to the methods described in the quality assurance reports published by the MWRA and the Center for Coastal Studies (Costa, Larson, and Stamieszkin, 2013). Phytoplankton were enumerated from 800 mL water samples after settling to 50 mL and vacuum aspiration, resulting in a 1 mL aliquot counted using an Olympus BH-2 compound microscope with phase contrast (Hunt et al., 2010; Costa, Larson, and Stamieszkin, 2013). Following visual identification, total concentration of phytoplankton in the sample was estimated based on original volume converted to cells per liter.” For this analysis and modeling exercise, we had to combine measurements to account for the fact that from 2000 to 2010, nitrate and nitrite were measured separately, while after 2010 they were consolidated into a single nitrate and nitrite measurement. For that reason, nitrogen species (nitrate, nitrite, and ammonium) were summed to a single measurement across the entire time series for the purposes of half-saturation measurements and modeling.

### Metatranscriptomic data collection

Metatranscriptomic samples were collected as described in Krinos et al. (2026). In brief, water was collected in carboys during monthly sampling trips and covered in dark film to block light. During cold water temperature conditions, ice packs were used to maintain similar temperatures to the collection conditions. Water was transported to the lab and filtered in triplicate using peristaltic pumps. Approximately 5 liters of water were filtered onto 0.8 micron mixed cellulase ester filters; less volume was filtered only in cases when samples were too dense to permit further filtration.

### Metatranscriptome sequencing and assembly

Metatranscriptomic data was collected as detailed in Krinos et al. (2026). In brief, RNA was extracted from sample filters using the Qiagen RNeasy kit. Library preparation was performed using a NEBNext Ultra II Directional RNA Library Prep Kit for Illumina (New England BioLabs, MA, USA) according to manufacturer protocol, including adding barcode indices for single-lane Illumina sequencing. To filter only eukaryotic mRNAs, RNA was poly-A selected using the poly-A mRNA magnetic isolation module. Approximately 45 samples per lane were sequenced on an Illumina NovaSeq S4 run at the Columbia Genome Center with paired-end 100 basepair reads (Krinos et al., 2026). Assembly was performed using the `eukrhythmic` pipeline, including quality evalution with `FastQC` (Andrews et al., 2012), assembly with `MEGAHIT` (Li et al., 2015) and `rnaSPAdes` (Bushmanova et al., 2019), preliminary functional annotations with `eggNOGmapper` (Huerta-Cepas et al., 2017), and taxonomic annotation with `EUKulele` (Krinos et al., 2021).

### Extraction of genes for internal ratio

We applied the same gene ratio calculation to all taxonomic groups that had all four genes present in sufficient abundances in the majority of samples. We subsequently estimated *K*_m,app_ as an apparent half-saturation for nitrogen species based on the exponentially declining relationship between investment in costly high-affinity transporters and investment in cellular machinery to transition available nitrate into more usable forms (nitrate reductase), using the expression introduced below. We used this exponential form because in highly nitrogen-depleted coastal marine environments, low-affinity transporters are often not found. Hence, we instead used a proxy for nitrogen utilization and assimilation via nitrate reductase (Smith et al., 2019), and summed all three nitrogen species despite often-depleted ammonium because we were interested in overall nitrogen stress. For phosphorus, we instead observed a standard linear relationship based on low- and high-affinity phosphate transporters. High-affinity phosphate transporters include sodium-dependent phosphate co-transporter *SLC34A* (Matsui et al., 2024) (also labeled via homology as sodium-dependent *Pho89* (Matsui et al., 2024) in the KEGG database), identified via KEGG ID K14683. Low-affinity phosphate transporters include *Pho87* (Matsui et al., 2024), identified via KEGG ID K14430 and used across taxa in the present study based on consistency of recovery.

The design of the investigation in selecting high- and low-affinity transporters and investigating the transition from high-affinity to low-affinity transporter use was inspired by past studies that have observed the transition in diatom transporter abundance from high- to low-affinity transporter abundance under increasing nutrient concentrations (e.g., John et al., 2007). To capture this transition, we leveraged the following equation for P (via orthophosphate, low-affinity P transporter K14430, and high-affinity P transporter K14683):

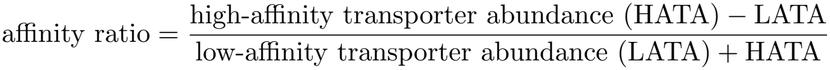

For nitrogen, based on the critically low concentrations of nutrients in the coastal ecosystem we studied, we instead adopted a utilization-based strategy to pinpoint the nutrient concentration at which ordinary nutrient metabolism becomes possible with cells, as indicated by balanced expression of nitrate reductase, an enzyme that will be induced by nitrate availability to initialize the processing of nitrate towards molecules like amino acids and nucleic acids. We hence used a modified form of the same equation for N (instead via the sum of nitrate/nitrite and ammonium measurements, and a constructed ratio between high-affinity N transporter K02575 and nitrate reductase, which was used as a substitute for the low-affinity nitrate transporter, which was relatively low-abundance in the dataset):

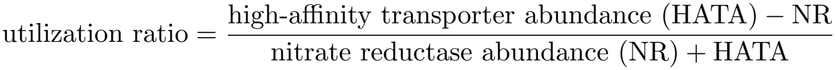

The affinity ratio and the utilization ratio were used alongside nutrient concentrations to estimate the *K*_m,app_ used as an equivalent estimate for *K_m_*, the half-saturation parameter normally measured directly or estimated via allometry.

### Niche model setup

In order to determine whether the half-saturation constants estimated from metatranscriptomes (*K*_m,app_) performed as well as half-saturation constants predicted from allometry (*K_m_*), we created a simple niche model using the *R^*^* principle from Tilman (1982) (and Tilman, Kilham, and Kilham (1982)). We used a consistent maximum growth rate (*µ*_max_) of 1 day^−1^ and a consistent mortality rate (*m*) of 0.2 day^−1^, and calculated *R^*^* via, where *K_m_* is used to indicate *K_m_* (allometrically-scaled parameters) or *K*_m,app_ (transcript-informed parameters):

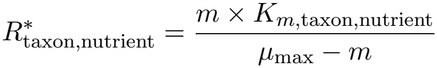

then calculated the distance from *R^*^* for each taxon and nutrient as

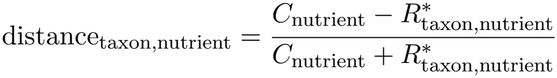

where *C*_nutrient_ is the respective nutrient concentration, using phosphate for phosphorus limitation, and combined nitrate, nitrite, and ammonium for nitrogen limitation for simplicity. Using the standard approach of Liebig’s law of the minimum to determine the dominant limitation (Liebig and Playfair, 1840), we calculated a “suitability index” at each timepoint via the minimum distance as compared between nitrogen and phosphorus distance metrics:

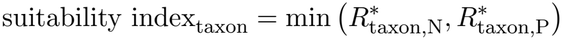

we calculated these suitability indices using *K_m_* values derived from allometric scaling in addition to *K*_m,app_ values derived via our transcript-informed trait estimation approach. *K_m_* values from allometric scaling were calculated via the formula:

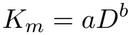

Where *D* represents cell diameter and values for *a* and *b* are given in Supplementary Table S4.

### Comparison to observations

We calculated *R^*^* values via allometrically-scaled half-saturation constants and transcript-informed half-saturation for each phytoplankton taxon according to the formula above. We calculated distances between these *R^*^* estimates for both nitrogen and phosphorus from the long-term nutrient measurements at CCB. We compared these distances, which we refer to as habitat suitability indices, to microscopic counts collected at CCB, and separately evaluated the model for all microscopic counts, and for the microscopic count data collected between 2000 and 2020 that was non-overlapping with the time period of metatranscriptomic data collection. We normalized microscopic counts to the maximum observed abundance of each taxon across the time series to make measurements intercomparable between taxa. Because mean calculated habitat suitability indices differed between allometry-informed (*K_m_*) and transcript-informed half-saturation constants (*K*_*m*, app_), we examined the upper 50th percentile of normalized microscopic count concentrations to the upper 50th percentile of nonzero habitat suitability indices. Our metrics focus on accurately diagnosing the presence of key taxa rather than identifying absence, because half-saturation constants do not effectively capture e.g., limitation of low-nutrient adapted taxa at high nutrient concentrations. Further, additional factors, such as grazing and trace nutrients, may limit phytoplankton growth and would not be captured by this model. Hence, excess nutrient relative to *R^*^* is a necessary but not a sufficient condition for high observed abundances, and is expected that high habitat suitability indices may not always predict high abundances. We considered the habitat suitability index to have accurately “captured” a nonzero upper 50th-percentile observation when the habitat suitability index was both greater than zero (indicating excess nutrient availability compared to the calculated *R^*^*), and in the upper 50th percentile of all habitat suitability indices calculated for that taxon. This approach ensured that neither half-saturation calculation approach was assessed as more accurate solely because the mean habitat suitability index was higher across all observed timepoints. We further compared the average habitat suitability indices of samples with count values above 25% of the maximum observed count for each taxon (with Welch’s two-sample *t*-tests to assess differences in the average suitability indices). This comparison was only performed for taxa from which we could reliably estimate order-level abundances from microscopic counts (e.g., groups that might have been counted in more ambiguous categories or did not have recorded Genus-level representatives were excluded).

## 3 Results

### Half-saturation constants can be predicted from fits between transporter gene ratio and environmental nutrients

We demonstrate the potential for using metatranscriptomic measurements of nutrient transporters for nitrogen and phosphorus, and nitrate reductase, which instead serves as metric for nitrogen utilization in heavily nutrient-limited systems, to estimate an apparent half-saturation constant for individual phytoplankton taxa (Figure 1). The key insight of this work is that normalization using internal gene ratios yields mechanism-based proxies for physiological rates. We construct internal gene ratios for two classes of genes–corresponding to an investment tradeoff–for each of these nutrients. For phosphorus, we evaluate this tradeoff based on affinity, and for nitrogen, we evaluate the tradeoff based on utilization.

**Figure 1:**
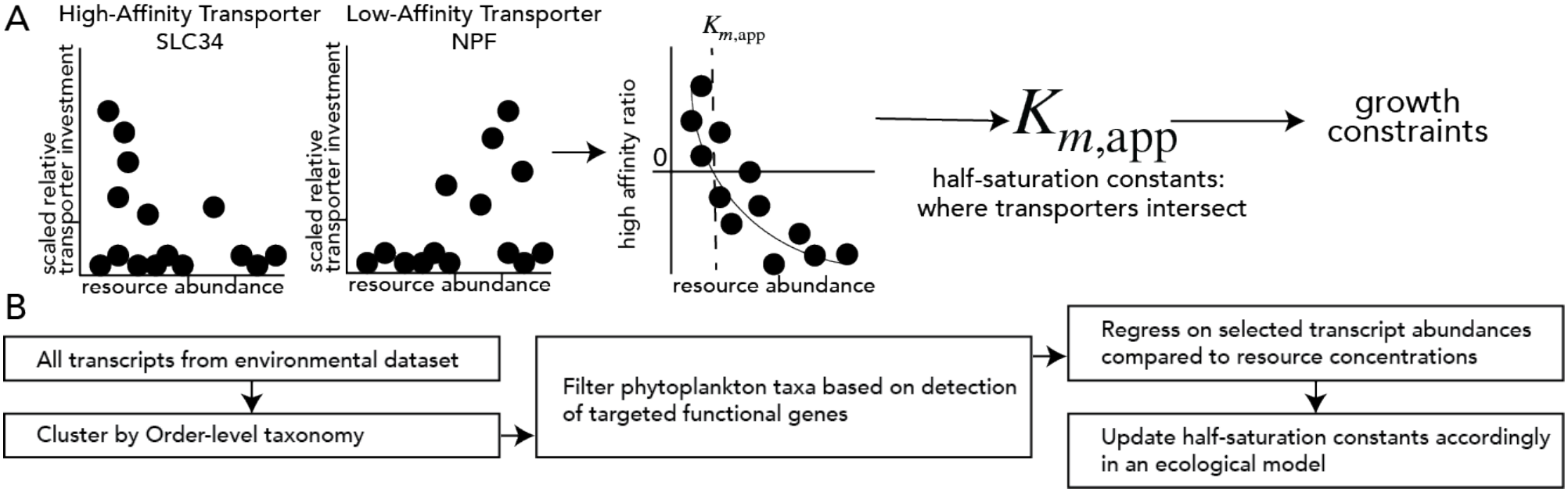
Summary of gene extraction workflow. A: transcriptome data approach, beginning with identification of genes (in the example, low- and high-affinity phosphate transporters) that correlate with resource abundance. A ratio is constructed between the relative abundances of the two selected genes, and that ratio is related to the relevant resource abundance (in this case, phosphate), resulting in a predicted half-saturation constant (*K_m_*_,app_) that approximates *K_m_* and which can be used to constrain growth in an ecological model. B: Flowchart for full process including the separation of taxonomic groups to predict half-saturation.

We chose the CCB dataset for deriving half-saturation contants with the gene ratio approach for several reasons: first, the relevance of coastal marine ecosystems to carbon cycling and the critical need to model those ecosystems, second, because phytoplankton groups were observed to have distinctive seasonalities in the dataset (Krinos et al., 2026), and finally, because a range of nutrient concentrations encompassing both the low-nutrient open ocean-like conditions and higher nutrient coastal-like conditions were observed during the time series. The group of taxa from which all four target genes were present in sufficient abundances included five dinoflagellates, two haptophytes, a cryptophyte, two chlorophytes, and ten diatoms. The total number of taxa from which either a nitrogen or a phosphorus half-saturation constant may be predicted based on gene presence included seventeen taxa for phosphorus and thirty taxa for nitrogen. Of these estimated apparent half-saturation constants, we retained eleven for phosphorus and twelve for nitrogen based on significance of the observed trend. Exemplar regression relationships are shown in Figure 2 and estimated half-saturation constants as derived from the relationship between gene ratios and environmental resource concentrations are summarized in Supplementary Table S2, Figure 3, and Supplementary Figures S2 to S5.

**Figure 2:**
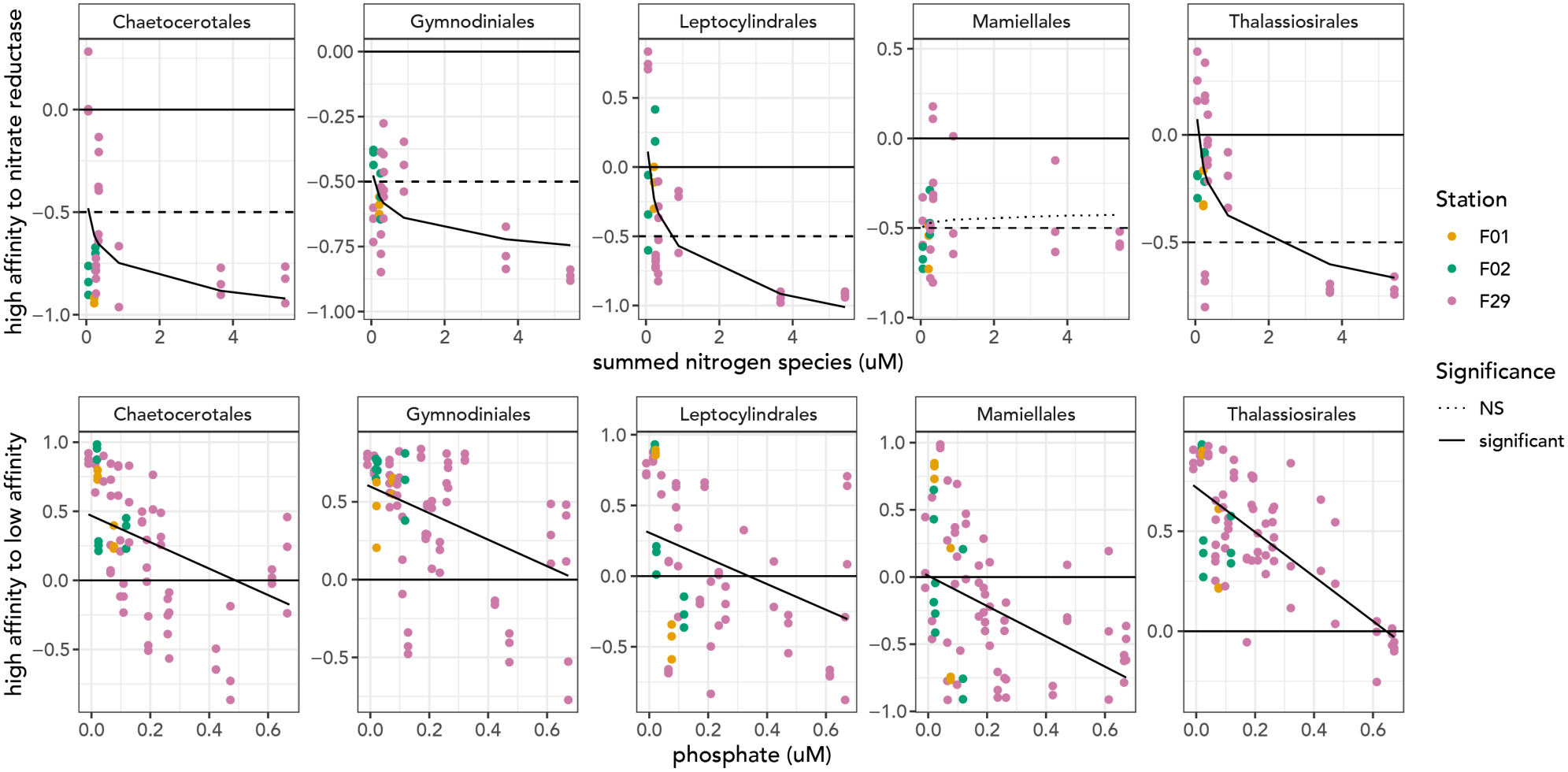
Selected relationships between environmental nitrogen (sum of nitrate, nitrite, and ammonium, top row) and phosphate (bottom row) for five taxa. Points are colored by station and the regression line is shown on each panel; regression lines are solid when they correspond to significant relationships. Horizontal lines denote zero and -0.5 for nitrogen species and zero for phosphate. All fits for both nitrogen and phosphorus are shown in Supplementary Figures S4 and S5.

**Figure 3:**
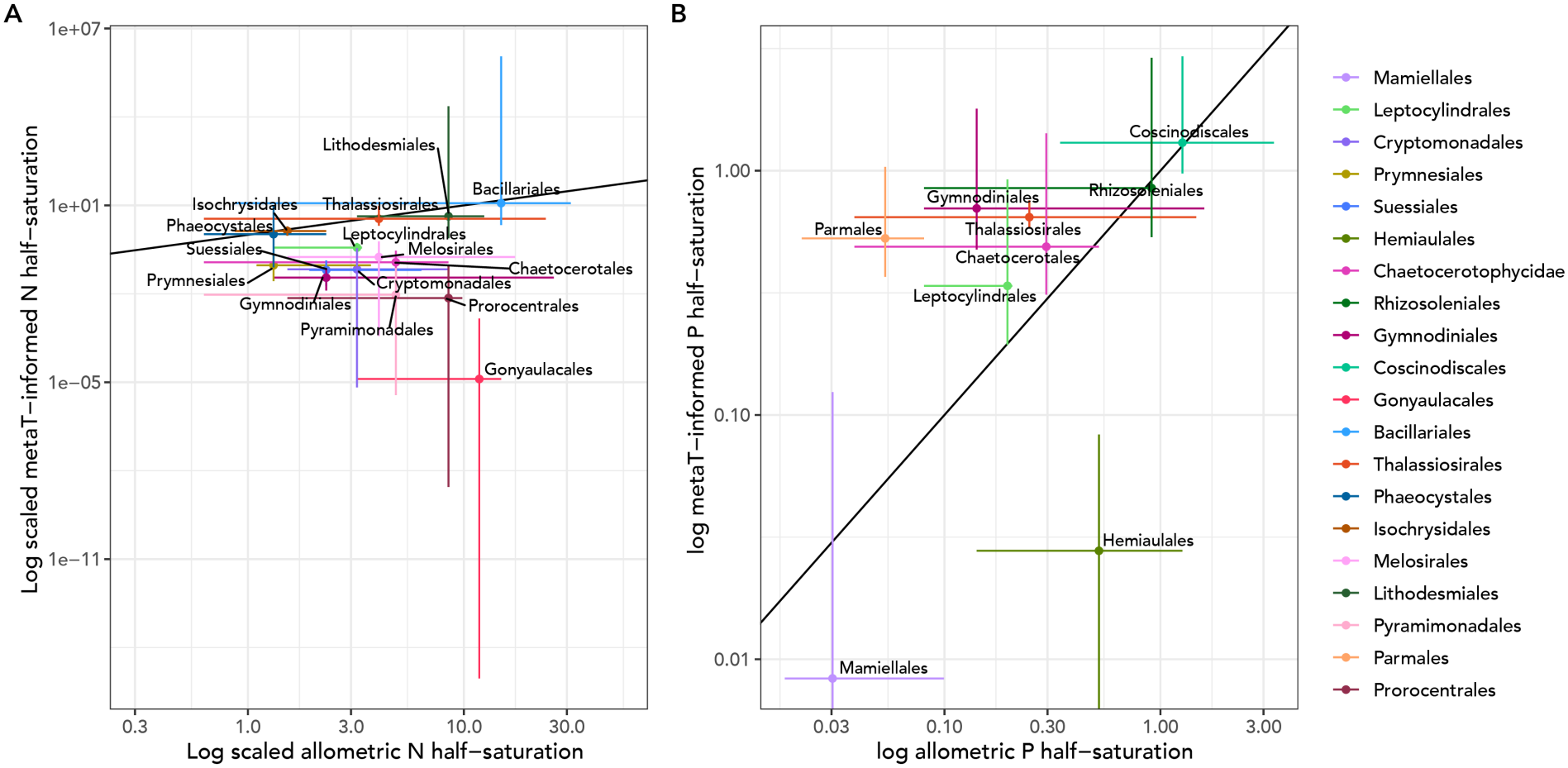
Comparison of transcript-informed half-saturation constants (y-axes) to those predicted via allometric scaling using representative cell diameters for each taxonomic group (x-axis) (A: nitrogen species half-saturation constants; B: phosphate half-saturation constants). Error bars show spread based on literature cell diameter values (for allometry) or bootstrapping of fits (for transcript-informed).

We further evaluated the generalizability of this method and the detectability of the nutrient transporter relationship under controlled laboratory conditions with a laboratory dataset (Shen et al., 2026). We found a similar scaling of transporter expression with increasing phosphorus availability, with high-affinity transporters decreasing in abundance proportionately more quickly than low-affinity transporters, providing strong empirical support for this method (Figure S14). A more detailed description of findings from the laboratory analysis is available in the Supplementary Materials.

### Estimated half-saturation constants diverge from allometric scaling

In trait-based ecosystem models, phytoplankton uptake of inorganic nutrients is often determined using allometric scaling with phytoplankton size. However, this approach is limited. While phytoplankton require multiple macronutrients for growth, allometric scaling with size alone is used identically between nutrients to determine half-saturation constants and other uptake parameters. As a result, these models do not encode differential preference for or capacity to use macronutrients. To compare data-informed estimation of apparent half-saturation constants estimated from metatranscriptomes to allometry, we relied on standard practice in ecosystem modeling studies. In a recent global trait-based microbial ecosystem model (Dutkiewicz et al., 2024), 9 size classes of diatoms were included, with a size range of 3 to 70 microns equivalent spherical diameter and corresponding estimated cell volumes 14.2 through 1.8×10^5^ cubic microns. For example, using default parameters for allometric scaling of half-saturation, diatoms in the model are assigned a phosphate half-saturation between 0.053 and 0.68 mmol of phosphorus per cubic meter. We used the same allometric scaling equations to estimate half-saturation constants from allometry based on reasonable average cell diameters derived from the literature and general size expectations for each Order evaluated (Supplementary Table S4).

We found that transcript-informed half-saturation constants were generally in the same quantitative range as half-saturation constants estimated from allometric scaling (Figure 3). However, there was not a full positive linear relationship: a linear model between allometry-derived and transcript-informed half-saturations excluding the Coscinodiscales (due to positive-sloping relationship, see Figure S5 and discussion in Supplementary Materials) yielded low agreement for phosphorus (phosphorus: allometry = 0.15+0.32 × metaT-informed; *R*^2^=-0.031, *p* = 0.41), and agreement for nitrogen mainly driven by larger values (nitrogen: allometry = −0.48 + 0.44 × metaT-informed; *R*^2^=0.33, *p* = 0.009). The average percentage distance of phosphorus half-saturation constants predicted from metatranscriptomes from allometric scaling constants was 22*±*16%, while the average distance of nitrogen half-saturation constants from metatranscriptomes from those derived from allometric scaling was 34*±*34% (Figure S1).

However, estimating a single point estimate for allometric scaling is challenging, as taxa typically span a range of cell sizes at the level of taxonomic Order. This is addressed in some ecosystem modeling simulations via the introduction of multiple diatom classes as in Dutkiewicz et al. (2024), but it is less straightforward to select a value when evaluating groups within which significant size variation is observed. We estimated the bounds of allometrically-scaled half-saturations based on observed cell diameter ranges (Supplementary Table S4), and included error bounds on predicted half-saturations from allometry via surveying the literature to identify a range of feasible sizes for each taxonomic Order in Figure 3. We also estimated the error in the transcript-informed parameters by bootstrapping the intercept estimate, and found that error was not consistently greater via one method or the other between allometric scaling and metatranscriptomics (Figure 3). In some cases, such as order Thalassiosirales, the error in the transcript-informed estimate was much smaller than the range of half-saturations plausible from allometry based on size variation within the taxonomic group (N ranges–metaT: 7.44, allometry: 23.3; P ranges–metaT: 0.17, allometry-1.43). Another notable example of a much stronger constraint provided by metatranscriptomics is order Gymnodiniales (N ranges–metaT: 0.057, allometry: 24.8; P ranges–metaT: 1.32, allometry: 1.52), the taxonomic order containing the genus *Karenia*, a toxic dinoflagellate with emergent blooms in the final years of the time series. While uncertainty exists in both allometric and transcript-informed model parameters, transcript-informed parameters are expected to become more precise with increased data density and can be extracted with a higher degree of taxon-specificity.

### Transcript-estimated half-saturation constants outperform allometry predictions

Using our habitat suitability model, we evaluated two metrics for the success of the habitat suitability model in capturing trends in microscopic counts–(1) predictability of events and (2) average habitat suitability scores at timepoints with relatively high microscopic counts. In these results, we include only microscopic counts measured between 2000 and 2020, which excludes the time period of the metatranscriptomic time series, but we show results for the entire microscopic count time series from 2000 to 2023 in the Supplementary Materials (Supplementary Table 5; Supplementary Figures S6, S8 to S10 and S13). We first calculated predictability of events as the proportion of the upper half of microscopic count events captured by a positive habitat suitability indices in the upper 50th percentile. We found that the habitat suitability indices calculated with the transcript-informed half-saturation constants captured more of the relatively-high abundance observed counts in five taxa, compared to only two taxa in which marginally more events were captured with allometrically-scaled parameters (1-2% more for allometrically-scaled, 4-13% more for transcript-informed; Table 5; Figure 4). Predictability of high-abundance events ranged from 26-67% for both allometry and transcript-informed parameters. Gymnodiniales, Prorocentrales, Gonyaulacales, Isochrysidales, and Thalassiosirales all had a higher proportion of upper 50th percentile count events captured by an upper 50th percentile nonzero habitat suitability index using transcript-informed parameters as compared to allometrically-scaled parameters. Next, we also evaluated the average habitat suitability index score among microscopic count events that were at least 25% of the maximum recorded event, and calculated statistics both for all years and only the years from 2000 to 2020 prior to metatranscriptomic data collection. Gonyaulacales (*t*=-2.72, *p*=0.021), Bacillariales (*t*=-3.14, *p*=0.008), Phaeocystales (*t*=-3.66, *p*=0.007), Isochrysidales (*t*=-12.78, *p*=0.003), and Cryptomonadales (*t*=-4.46, *p*=4.25*e*^−5^) had higher average habitat suitability indices among count events that were at least 25% of the maximum observed value for transcript-informed predictions as compared to predictions made with allometrically-scaled half-saturation constants (one-sided *t*-tests; Figure S7). Despite having higher detectability using transcript-informed parameters than with allometric scaling, Gymnodiniales was the only group with a significantly higher distribution of habitat suitability indices at timepoints with > 25% of the maximum observed count for each group for allometric scaling half-saturations compared to transcript-informed half-saturations (*t*=4.14, *p*=0.00011).

**Figure 4:**
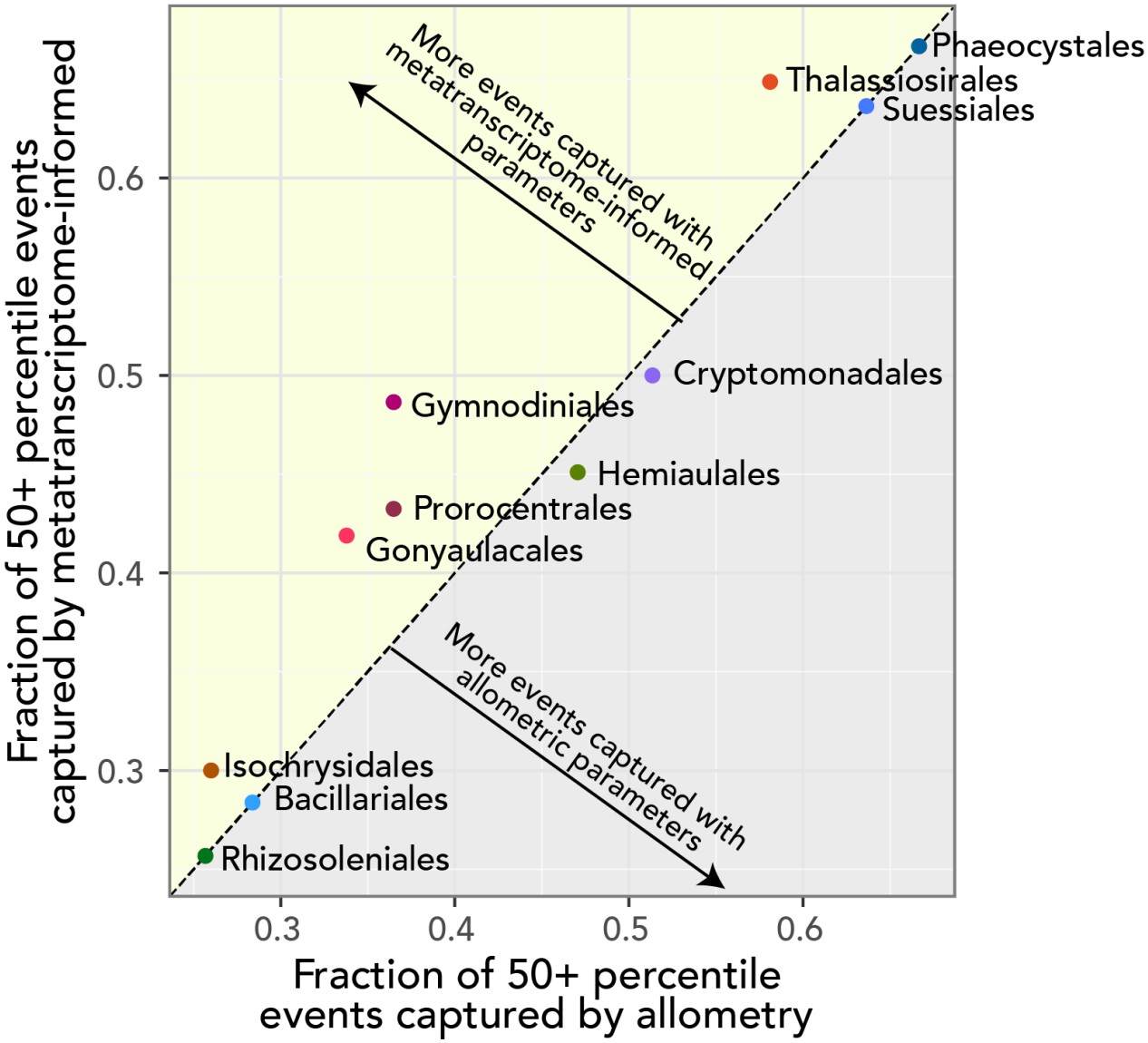
Niche model results derived from nutrient data from 2000 to 2020. The *x*-axis shows the proportion of 50+ percentile microscopic count events for each taxonomic group identified via a habitat suitability index in the upper 50th percentile using *R^*^* values calculated from allometrically-scaled half-saturation constants for each nutrient. The *y*-axis shows the same metric, but using transcript-informed half-saturation constants for each nutrient.

## 4 Discussion

Nutrient limitation is a key process impacting marine phytoplankton, critical contributors to global carbon cycling (Falkowski, 1994). Refined estimates of nutrient tolerance in diverse phytoplankton taxa are essential to predict phytoplankton phenology, community composition, and overall biomass (Tilman, Kilham, and Kilham, 1982; Litchman et al., 2006) via ecosystem modeling approaches essential to describing ocean processes (Follows and Dutkiewicz, 2011). We have presented a novel framework for leveraging insights from community gene expression data directly into existing ecosystem modeling infrastructure for globally-important marine phytoplankton and demonstrated its effectiveness. We compare our approach directly to a standard allometric scaling procedure commonly implemented in ecological modeling schemes within biogeochemical models (Dutkiewicz et al., 2024). We find that our transcript-informed model parameters match the magnitudes and trends among half-saturation constants, but differ qualitatively from estimates based on allometry. Informing apparent half-saturation constants directly from molecular data permits greater taxonomic resolution and allows predicted half-saturation constants to deviate from allometry, as expected due to taxonomic differences in physiological strategies (Mulder and Hendriks, 2014; Edwards et al., 2012).

**Table 1:** Proportion of top 50th percentile microscopic count measurements in the top 50th percentile of nonzero habitat suitability scores using transcript-informed and allometrically-scaled half-saturation constants.

| Organism | Transcript-informed | Fraction of total, transcript-informed | Allometric scaling | Fraction of total, allometric scaling | total count |
|---|---|---|---|---|---|
| Bacillariales | 21 | 0.28 | 21 | 0.28 | 74 |
| Cryptomonadales | 37 | 0.50 | 38 | 0.51 | 74 |
| Gonyaulacales | 31 | 0.42 | 25 | 0.34 | 74 |
| Gymnodiniales | 36 | 0.49 | 27 | 0.36 | 74 |
| Hemiaulales | 23 | 0.45 | 24 | 0.47 | 51 |
| Isochrysidales | 15 | 0.30 | 13 | 0.26 | 50 |
| Phaeocystales | 22 | 0.67 | 22 | 0.67 | 33 |
| Prorocentrales | 32 | 0.43 | 27 | 0.36 | 74 |
| Rhizosoleniales | 19 | 0.26 | 19 | 0.26 | 74 |
| Suessiales | 7 | 0.64 | 7 | 0.64 | 11 |
| Thalassiosirales | 48 | 0.65 | 43 | 0.58 | 74 |

Nutrient uptake by marine microbes is not controlled exclusively by cell size, but rather by a series of ecological tradeoffs that govern a particular taxon’s nutrient uptake strategy, including adaptive pressures imposed by differential grazing stress (Sunda and Hardison, 2010). Other potential contributors include cell shape, for example the impact of shape on local turbulence and capacity for diffusive nutrient uptake (Pahlow, Riebesell, and Wolf-Gladrow, 1997), the impact of vacuolation–the development of vacuoles–on nutrient required per unit surface area in some phytoplankton (Flynn, Skibinski, and Lindemann, 2018), large nutrient storage quotas (Wang et al., 2022), or variation in specific transporters used and their density in the cell membrane (Armstrong, 2008; Norris et al., 2021), and environmental conditions (Arnaldos et al., 2015). The presence of these strategies underlies the importance of biodiversity in predicting species distributions and determining future resilience of key taxa to environmental change. Trait-based modeling approaches that rely on allometric scaling often reduce diversity to a few major functional groups, limiting the ability to predict biodiversity and its ecological consequences. However, measuring the nutrient affinity of individual taxa is a challenging and laborious process that is frequently not generalizable across taxa.

We argue that when models are designed to prioritize simulating biological diversity or future changes in abundance and diversity, a data-driven approach informed by direct measurement of measured transport activity may be more appropriate than generalizing based on cell diameter. Measuring these factors directly is challenging in the laboratory and frequently impossible in the field, making metatranscriptomes an attractive option to merge a theoretical framework for the relationship between surface area to volume ratio and nutrient half-saturation with an empirical metric for apparent nutrient half-saturation. With higher-resolution measurements or paired laboratory or incubation experiments, transcript-informed parameters could account for these hidden effects of biological diversity with greater fidelity. Here we evaluated the impact of the metatranscriptome-derived parameters using niche modeling rather than an explicit population modeling approach because we have not estimated the full collection of parameters necessary to predict ecosystem dynamics, especially parameters related to controls on phytoplankton growth, namely mortality and grazing. For this reason, we solely predict taxon presence rather than absence. In the future, additional diagnostic parameters may become predictable directly from metatranscriptomes. Synthesizing transcript-informed parameters with other approaches for determining ecological parameters (Fennel et al., 2022) is a natural next step for evaluating the ecosystem-scale impacts of diversity in function.

We found that different taxa within the same broad functional group can have different predicted nutrient uptake affinities, the presence of which drives the ability of taxa to persist during periods of nutrient limitation. Nutrient limitation is a significant phenomenon in marine systems and can be a feature of the geography and physical characteristics of a water column (Dai et al., 2023; Moore et al., 2013) or can appear following algal blooms or other successional changes (Howarth, 1988; Grosse, Brussaard, and Boschker, 2019). This persistence underlies ecosystem stability, and critically relies on a simultaneous response to multiple limiting nutrients. Previous work has shown that phytoplankton taxa do not necessarily uniformly scale the capacity to uptake both nitrogen and phosphorus with increasing cell volume, potentially due to asymmetric selective pressures for different nutrients (Edwards et al., 2012; Edwards et al., 2015). In our analysis, we note that the dominant limitation shifted from nitrogen to phosphorus for several taxa and timepoints using transcript-informed parameters compared to allometrically-scaled parameters (Supplementary Figures S7 and S8), indicating that using these custom parameters may not only increase niche specificity, but also our interpretation of which macronutrient is limiting. Our transcript-informed method can go beyond taxonomically-limited direct observations to reveal changes in ecosystem composition through a multi-parameter analysis informed by nutrient availability. Because shifting community function as a result of nutrient limitation may not be evident from more commonly-collected summary proxies of phytoplankton ecosystem health (e.g., chlorophyll), transcript-informed parameterizations can fill the gap and address how taxon-specific responses to nutrient limitation underlie phytoplankton diversity and whole ecosystem function.

While diatoms were most consistently abundant throughout the time series and most reliably had recoverable expressed and annotated genes for our four targets, we successfully recovered gene ratios from fifteen other phytoplankton taxa in distinct phyla. This result indicates that our transcript-informed modeling approach can be broadly applied and is successful for diverse taxa. A more comprehensive dynamic range of resource concentrations would likely make the method applicable to taxa with higher resource quotas. Given the nature of our method, increasing measurement density across a dynamic range of nutrient concentrations may improve the fidelity of our apparent half-saturation constant predictions, particularly for taxa with high nutrient half-saturation (Supplementary Materials 0.0.2). Our analysis was limited by the fact that some taxa only appeared in sufficient numbers at one end of the nutrient range. However, the repeated time series metatranscriptomes within this dataset is what enables our parameter estimation approach, highlighting the importance of long-term monitoring towards integrative understanding of ecosystems (Murray and Krebs, 2024). Further, the transcript-informed half-saturation traits modestly outperformed prediction of high-abundance phytoplankton count events in a simple niche model as compared to allometrically-scaled half-saturation constants. We acknowledge that in some cases, average habitat suitability was globally higher across all points using the transcript-informed half-saturation constants. However, we note that because a positive habitat suitability index is a necessary, but not a sufficient, condition for observed phytoplankton biomass accumulation, negative values when phytoplankton taxa were clearly present is a more serious issue than positive suitability indices when phytoplankton taxa were absent. One limitation in comparing species abundances with the niche model is that phytoplankton counts are not universally related to -omics-based measurements of phytoplankton communities, as inconsistencies may arise from accurate labeling or challenges with visualizing small or irregular cells. Generally, metatranscriptomes may be more efficient at detecting taxon presence due to the ability of this method to capture trace amounts of RNA and to circumvent challenges with morphological identification. As a result, some taxa may be better represented in the microscopy dataset than others, resulting in an incomplete validation dataset. Hence, with appropriate testing in experimental settings, transcript-informed methods may be used with higher precision than the microscopic counts used as the ground truth for this study.

We used preliminary predictions from a time series with annual and decadal nutrient variability to test the importance of trait variability to phytoplankton nutrient habitat, but in the future extracting these traits independently from other datasets varying in both space and time will be illuminating. This is an important contribution of the use of metatranscriptomic datasets, especially because it has been shown across different biological systems that scaling relationships for physiological parameters may vary systematically with taxonomy (Sileshi, Nath, and Kuyah, 2023). Compiling data across ecosystems and taxa will provide insight both into taxonomic variation in nutrient resilience as well as extensibility of the approach to new environments. While we know that nutrient utilization can be highly taxon-specific, even to the subspecies level (Carpenter and Guillard, 1971; Giesler et al., 2025), here we were limited in our level of taxonomic resolution to achieve broad gene recovery coverage. We used order-level phytoplankton annotations, but in environments with higher diversity or average abundance, it may be plausible to use a higher level of taxonomic specificity.

Our method advances the still-evolving field of environmental metatranscriptomics–a powerful data type that yields instantaneous insight into the physiological response of environmental taxa to rapidly changing physical and chemical conditions–by demonstrating the capacity of this data type to inform the parameters of ecosystem models. Metatranscriptomes can continue to be reannotated and compiled as analysis methods change, including across datasets collected over larger spatial extents. Further, as sequencing costs continue to decline and availability continues to increase (Abdi et al., 2024), use of spatiotemporally-tailored data to derive these parameters will become increasingly feasible and important. Importantly, our model clarifies traits of related taxa by leveraging mature metatranscriptomic datasets with repeated measures over a range of environmental conditions. Transcript-informed trait inference can be applied to diverse functional responses extending to other physiological parameters as well, including beyond nutrient limitation. This will be achieved via inventorying for relevant, interpretable functional genes for other functions, for example light harvesting machinery or senescence. By using multiple genes to construct an internal ratio, the approach can be applied regardless of whether the transcriptomic data are relative or absolute. Our approach to metatranscriptomic data will hence facilitate a new era for environmental gene expression data generation and annotation. We urge the community to focus on identifying key diagnostic genes that are compatible with standard annotation pipelines and predictive of ecological function. The identification of those genes will accelerate the reannotation of growing global metatranscriptomic data to catalog quantifiable trait variation across environmental microbial taxa.

## 5 Conclusion

Our work addresses a key trait of phytoplankton by using diversity-constrained sequence data to represent nutrient tolerances. We use the nutrient half-saturation values that we estimate from gene abundances alone in a niche model that predicts 20 years of phytoplankton habitat. Predictions made with transcript-informed parameters were more accurate than those made with standard allometric scaling. This demonstrates that phytoplankton traits beyond cell size and detectable with transcriptomics provide critical adaptations for persistence under low nutrient conditions. Our work has the potential to be adapted to multiple taxonomic, temporal, and spatial scales without labor-intensive and taxonomically- and environmentally-biased laboratory studies. Further, deriving trait predictions from global data will enable robust inclusion of estimated traits in global ecosystem models. The parameter estimation framework introduced in this study has the potential to generalize to other parameters and establishes the capacity for using metatranscriptomics to more precisely estimate key traits and hence increase predictive ability in dynamic microbial ecosystems.

## Acknowledgments

We gratefully acknowledge Harriet Alexander for support in generation of the Cape Cod Bay dataset and for helpful conversations about the approach.

## Availability of data and material

The metatranscriptomic time series and microscopic counts used in this analysis are available in the supplemental material of Krinos et al. (2026) (sequence data are deposited in the NCBI Sequence Read Archive under accession number PRJNA1520463). All model code and data for this analysis are available in `GitHub` repository: https://github.com/akrinos/2026-krinos-metaT-informed.

## Authors’ contributions

A.I.K. designed the study, analyzed the data, constructed the models, and wrote the manuscript with M.A.F. M.A.F. supported model design and data analysis. M.M.B. led the original dataset generation, provided collaborative support, and reviewed the manuscript.

## Declarations

### Ethics approval and consent to participate

Not applicable.

### Consent for publication

Not applicable.

