## Supplemental Materials for "Transcript-informed traits to inform diverse phytoplankton ecological responses"

### Supplementary Materials

##### 0.0.1 Comparison of field patterns to a laboratory dataset

To validate our use of transporters for estimating nutrient half-saturation constants, we used a laboratory dataset from Shen et al. (2026). In this dataset, the diatom *Chaetoceros curvisetus* is exposed to three different phosphate concentration levels, referred to by the authors as low phosphorus stress, medium phosphorus, and high phosphorus, corresponding to micromolar concentrations of 1, 10, and 36, respectively. Despite the very high concentration of phosphate used in the high phosphorus treatment, this treatment still had the fastest and highest total sustained diatom growth in the authors' study (Shen et al., 2026). Hence, while we observed that the high-affinity transporter abundance still outpaced the abundance of the diagnostic low-affinity transporter (Figure S14A and B), it is plausible that this laboratory-acclimated organism does experience higher sustained growth rates at even higher levels of orthophosphate, as indicated by our ratio model for the apparent nutrient half-saturation (Figure S14C). Because the abundance of the high-affinity transporter was so much greater than that of the low-affinity transporter, we also calculated the apparent half-saturation ratio using values for each transporter's abundance normalized by the maximum abundance of each transporter type in this dataset, resulting in a nutrient half-saturation more commensurate with expected maximum nutrient half-saturations observed in the field. Hence, this laboratory validation exercise confirmed the presence of nutrient-responsive trends in the high- and low-affinity transporters, and the observation that high-affinity transporter abundance (Figure S14B) declines more rapidly than low-affinity transporter abundance (Figure S14A) with increasing nutrient concentration, but questions about the behavior of the organism under laboratory conditions with long-term access to high resources makes validation of the apparent half-saturation challenging. Based on the paper's report that the diatom continued to demonstrate a growth advantage at these exceptionally high levels of phosphorus, it is plausible that the functional half-saturation level is indeed higher than the phosphate concentrations tested, though environmentally these levels are frequently unrealistic in the ocean (but demonstrated in high-nutrient coastal environments (NOAA National Estuarine Research Reserve System (NERRS), 2026)).

##### 0.0.2 Positive relationships between nutrient concentrations and transporter ratio

In a few cases in the model fitting procedure for both nitrogen utilization (Figure S4) and phosphorus affinity (Figure S5), we encountered unexpectedly positive relationships, in which the scaled expression of high-affinity transporters appeared to increase with nutrient availability. A notable example of this pattern was order Coscinodiscales for phosphorus affinity (Figure S5). We note that identifying the intercept in this relationship recovers a half-saturation similar to the value that would be predicted for this taxonomic order via allometric scaling. We hypothesize that the appearance of these positive relationships is because the concentration of the nutrient in CCB never reached a concentration close to the preferred concentration of the nutrient over the sampling period. This observation also parallels the laboratory dataset we used for validation (Shen et al., 2026), wherein expression levels of high-affinity transporters remain relatively high even at phosphate concentrations that exceed the maximum values observed in CCB, complicating interpretation of the affinity ratio.

##### 0.0.3 Validation with microscopic counts over the entire time series

To minimize concerns that because modeled metatranscriptomic half-saturation constants were derived from -omics observations in 2021-2023, we excluded these years from validation in most of the main Results and Discussion. However, because microscopic counts are independent of metatranscriptomic measurements, here we have included the same figures and metrics with all measurements from 2000 to 2023 included.

We similarly evaluated the average habitat suitability index score among microscopic count events that were at least 25% of the maximum recorded event for the period of 2000 to 2023 during which time microscopic counts were collected. Gonyaulacales ($t$=-3.27, $p$=0.0048), Bacillariales ($t$=-3.14, $p$=0.008), Phaeocystales ($t$=-3.66, $p$=0.007), Isochrysidales ($t$=-2.41, $p$=0.037), and Cryptomonadales ($t$=-4.50, $p$=3.57$e^{-7}$) had higher average habitat suitability indices among count events that were at least 25% of the maximum observed value for transcript-informed predictions as compared to predictions made with allometrically-scaled half-saturation constants (one-sided $t$-tests; Figure S7). Despite having higher detectability using transcript-informed parameters, Gymnodiniales was the only group with a significantly

| Organism | Transcript-informed | Fraction of total, transcript-informed | Allometric scaling | Fraction of total, allometric scaling | total count |
|---|---:|---:|---:|---:|---:|
| Bacillariales | 25 | 0.29 | 25 | 0.29 | 86 |
| Cryptomonadales | 45 | 0.52 | 45 | 0.52 | 86 |
| Gonyaulacales | 34 | 0.40 | 29 | 0.34 | 86 |
| Gymnodiniales | 43 | 0.50 | 32 | 0.37 | 86 |
| Hemiaulales | 22 | 0.42 | 24 | 0.46 | 52 |
| Isochrysidales | 18 | 0.29 | 16 | 0.26 | 62 |
| Phaeocystales | 27 | 0.69 | 27 | 0.69 | 39 |
| Prorocentrales | 38 | 0.44 | 32 | 0.37 | 86 |
| Rhizosoleniales | 21 | 0.24 | 21 | 0.24 | 86 |
| Suessiales | 7 | 0.64 | 7 | 0.64 | 11 |
| Thalassiosirales | 57 | 0.66 | 51 | 0.59 | 86 |

Supplementary Table 5: Proportion of top 50th percentile microscopic count measurements in the top 50th percentile of nonzero habitat suitability scores using transcript-informed and allometrically-scaled half-saturation constants. These comparisons are calculated for the entire time series from 2000 to 2023.

higher distribution of habitat suitability indices at timepoints with $> 25\%$ of the maximum observed count for each group for allometric scaling half-saturations compared to transcript-informed half-saturations ($t$=-4.14, $p$=0.00011).

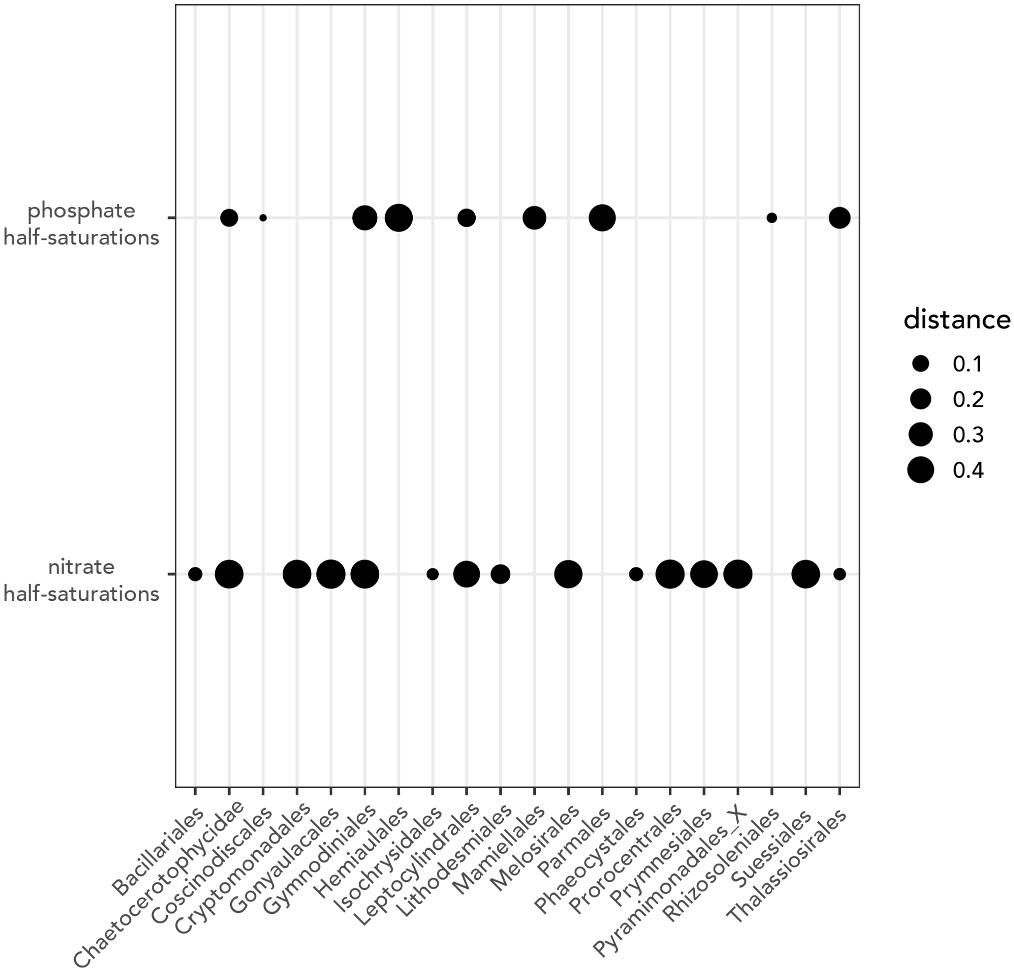


Supplementary Figure S1: Distances between transcript-informed half-saturation constants and half-saturation constants as predicted by allometry.

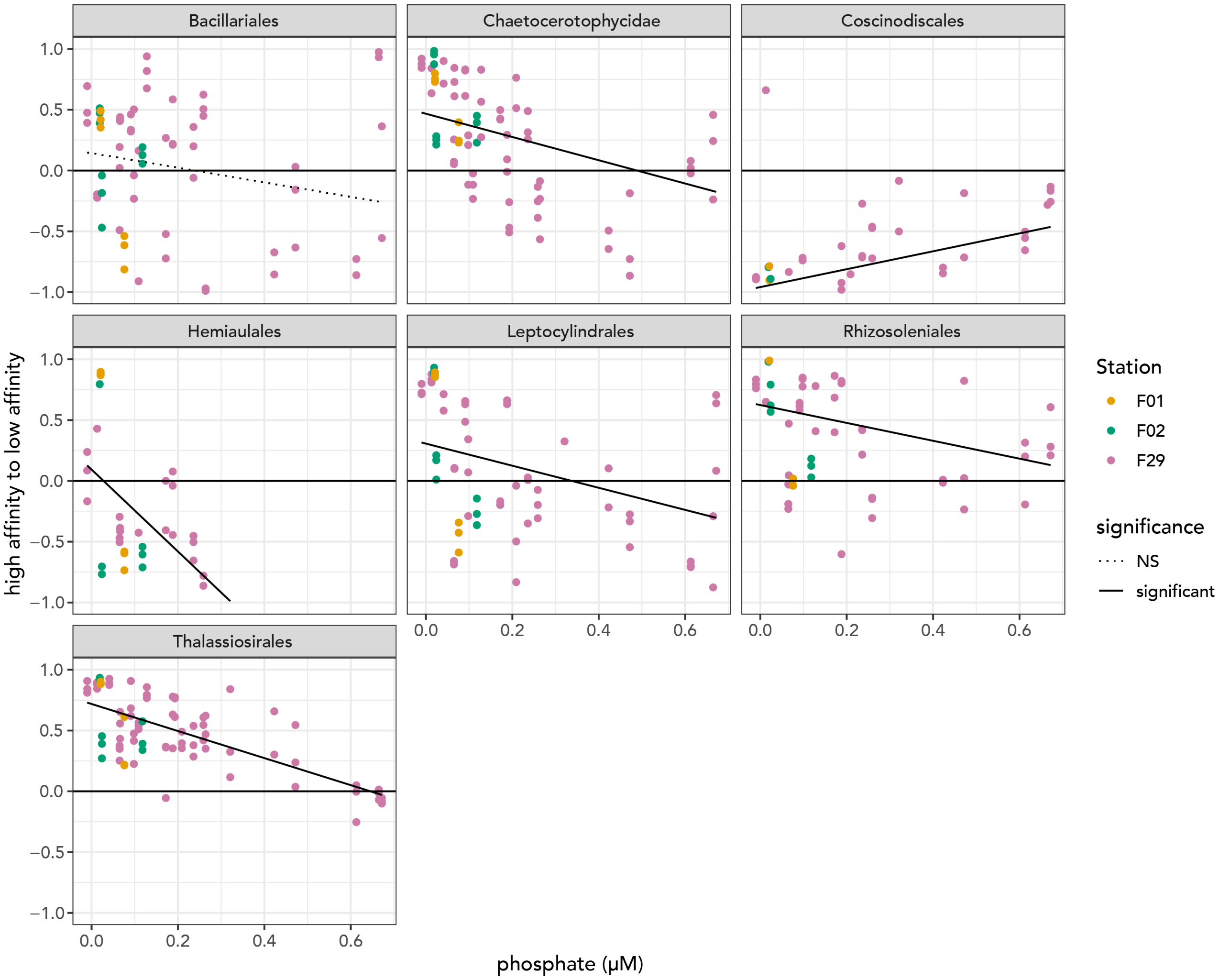


Supplementary Figure S2: Relationship between normalized abundance of high-affinity and low-affinity phosphate transporters for diatoms, which was used to identify the viability of using this transcript-informed approach for estimating apparent half-saturation. The estimated ratio is on the y-axis and the environmental micromolar concentration of phosphate is on the x-axis. A linear regression model is shown with a line; the line is solid if the regression was statistically significant. The horizontal line shows where the abundance of high- and low-affinity transporters is in balance, which was used to estimate apparent half-saturation.

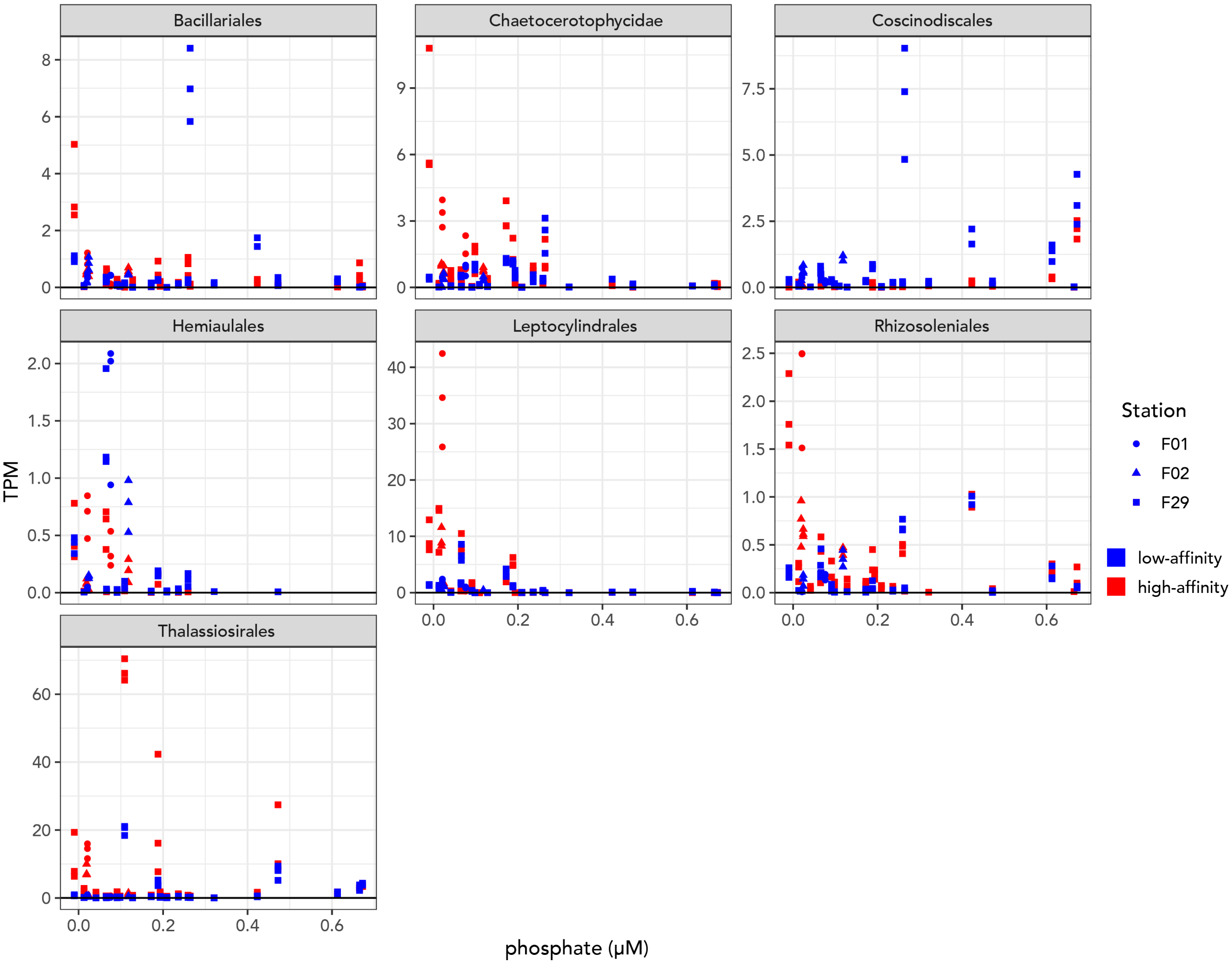


Supplementary Figure S3: Raw abundance values for high- and low-affinity phosphate transporters for the diatoms that were used to motivate the ratio-based approach. High-affinity transporter scaled abundance (transcripts per million (TPM); y-axis) is shown with red points, while low-affinity transporter abundance is shown with blue points. These values are not scaled by the overall abundance of each taxonomic group.

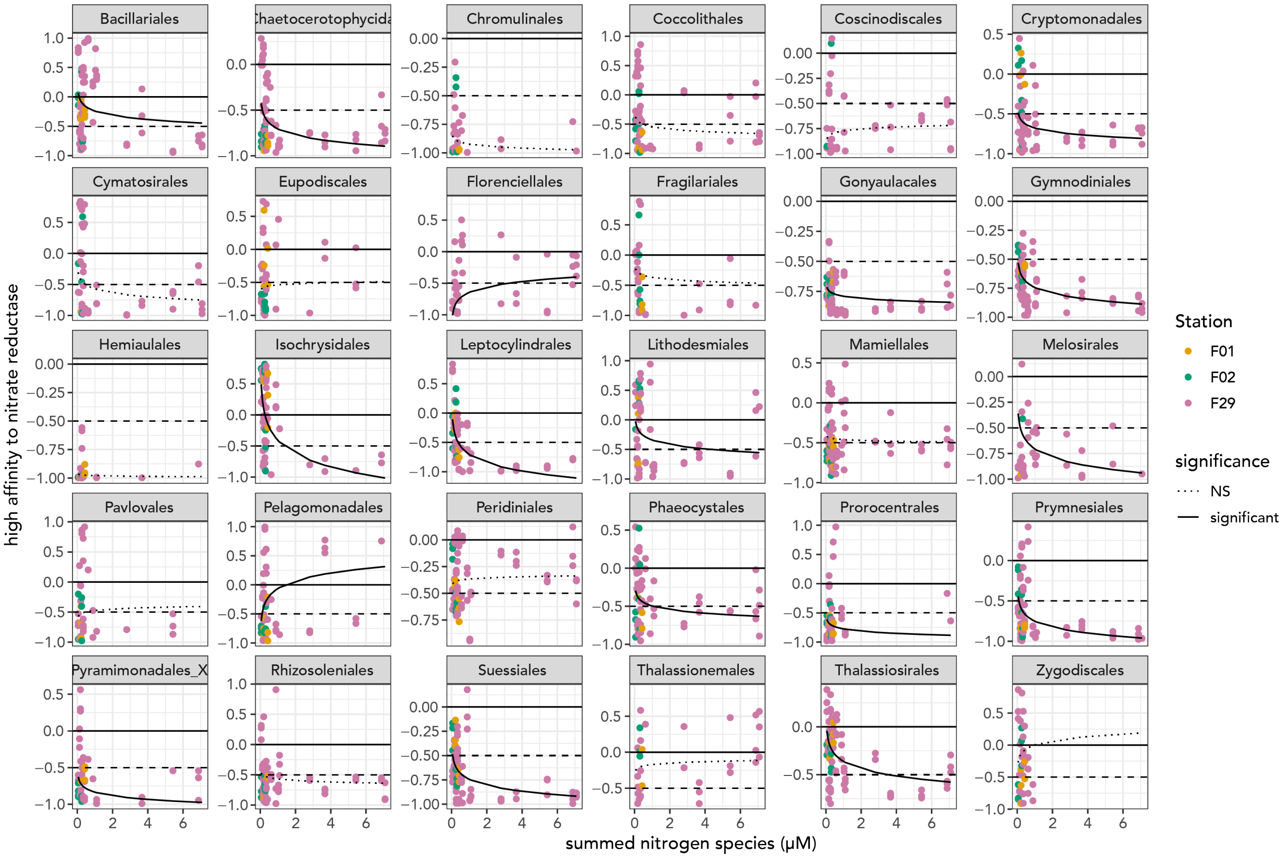


Supplementary Figure S4: All relationships between scaled ratio (between high-affinity transporters and nitrate reductase; y-axis) and nitrogen species concentration (sum of nitrate, nitrite, and ammonium; x-axis) for all taxa for which the two genes were present in a sufficient proportion of samples. The dotted horizontal line shows the threshold value used for estimating the apparent half-saturation constant, while the linetype of the regression line depicts the significance of the regression (solid lines indicate a significant estimated relationship).

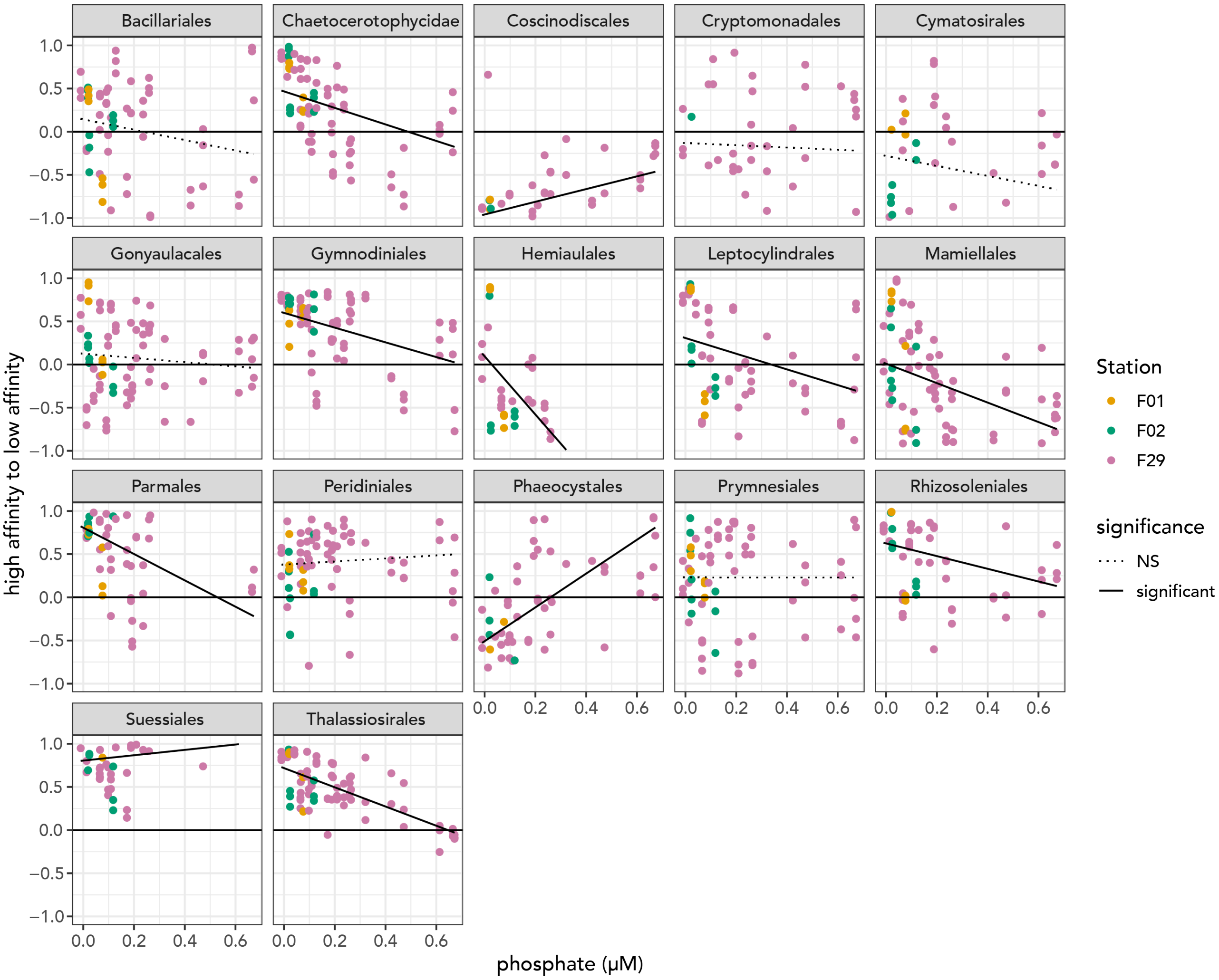


Supplementary Figure S5: All relationships between scaled ratio (between high-affinity transporters and low-affinity transporters; y-axis) and phosphorus species concentration (orthophosphate; x-axis) for all taxa for which the two genes were present in a sufficient proportion of samples. The horizontal line shows the threshold value used for estimating the apparent half-saturation constant, while the linetype of the regression line depicts the significance of the regression (solid lines indicate a significant estimated relationship).

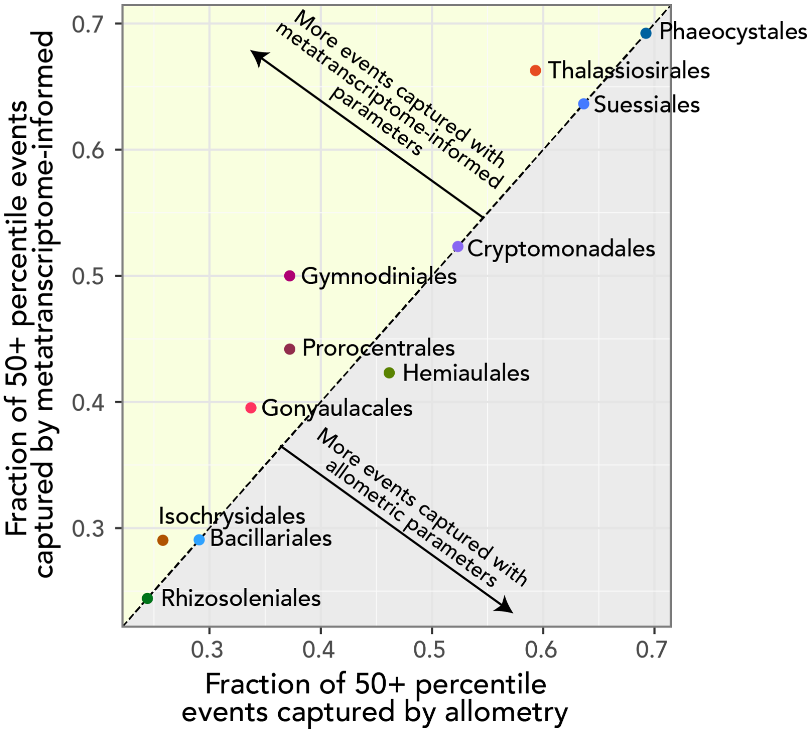


Supplementary Figure S6: Niche model results derived from nutrient data from 2000 to 2023. The $x$-axis shows the proportion of 50+ percentile microscopic count events for each taxonomic group “captured” via a habitat suitability index in the upper 50th percentile using $R^*$ values calculated from allometrically-scaled half-saturation constants for each nutrient. The $y$-axis shows the same metric, but using transcript-informed half-saturation constants for each nutrient.

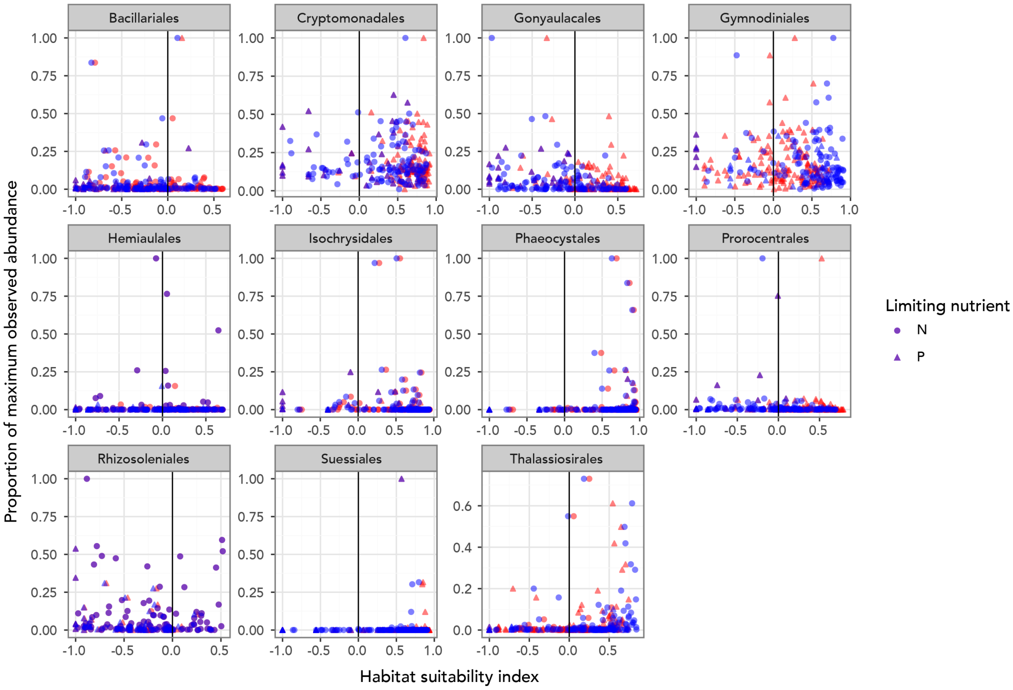


Supplementary Figure S7: Habitat suitability indices ($x$-axis) compared to the proportion of maximum microscopic count abundance ($y$-axis) for each of the taxa for which we had sufficient microscopic count data to compare. Shapes of points indicate whether nitrogen or phosphorus was limiting according to Liebig's law of the minimum. Points are shown between 2000 and 2020.

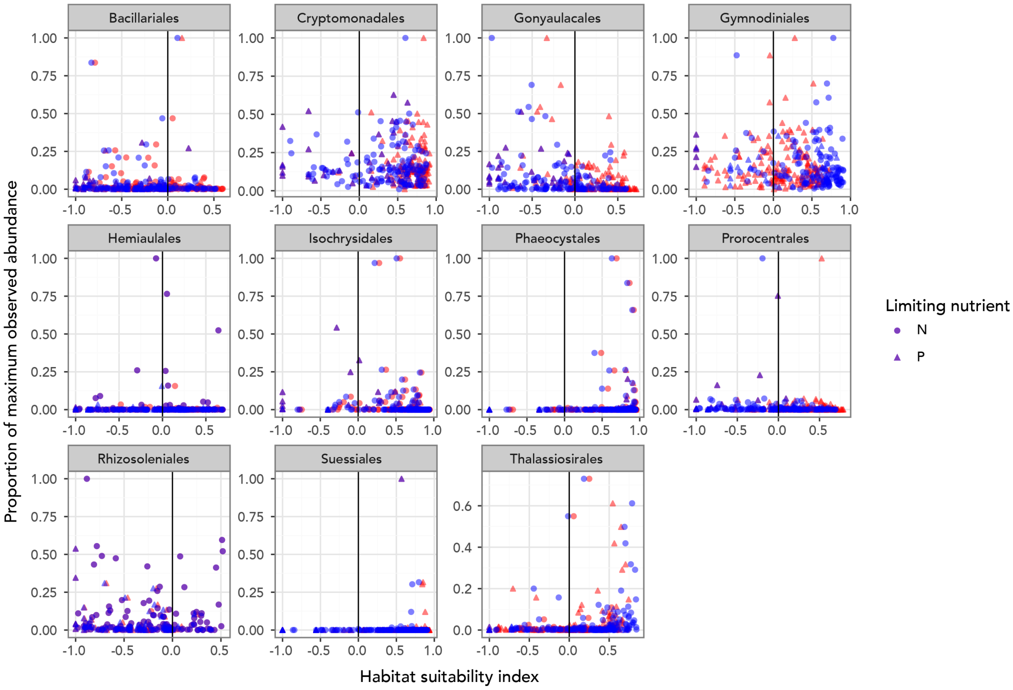


Supplementary Figure S8: Habitat suitability indices ($x$-axis) compared to the proportion of maximum microscopic count abundance ($y$-axis) for each of the taxa for which we had sufficient microscopic count data to compare. Shapes of points indicate whether nitrogen or phosphorus was limiting according to Liebig's law of the minimum. Points are shown between 2000 and 2023.

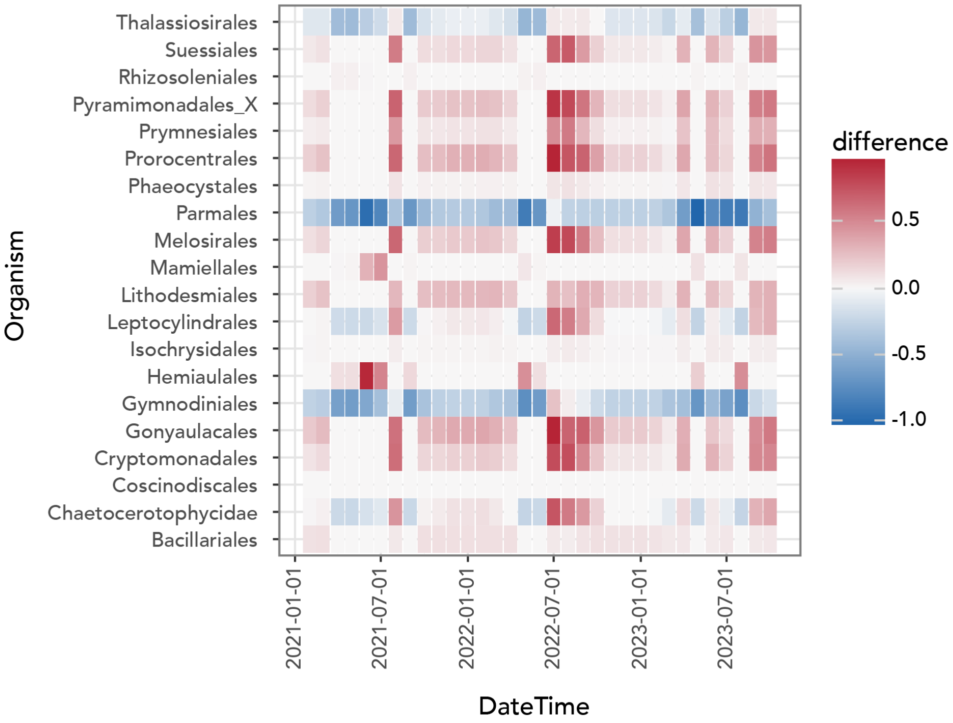


Supplementary Figure S9: Difference between transcript-informed and allometry-based habitat suitability indices in the last three years of the time series during which metatranscriptomes were collected.

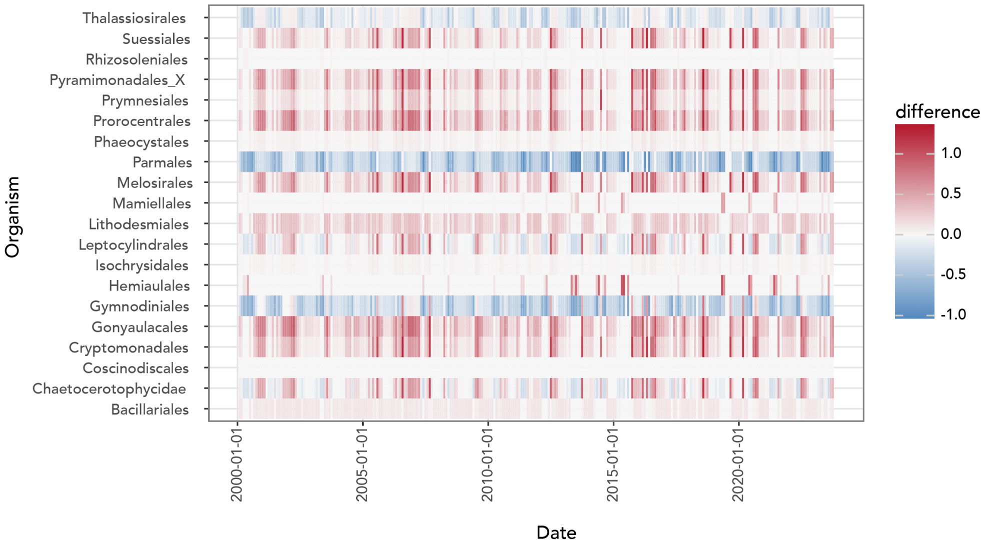


Supplementary Figure S10: Difference between transcript-informed and allometry-based habitat suitability indices for the entire time period of nutrient measurements.

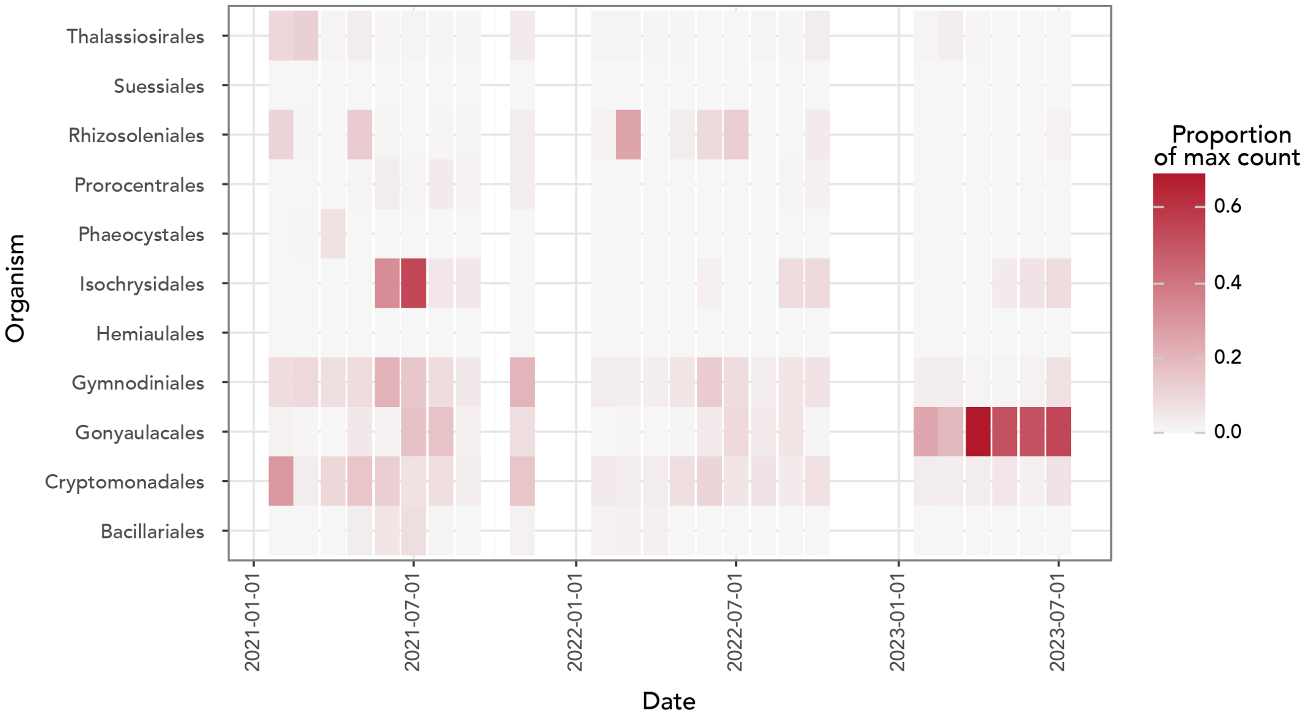


Supplementary Figure S11: Time series of proportion of maximum microscopic counts recorded for each of the taxa which could be related to visually-observed categories from 2021 to 2023.

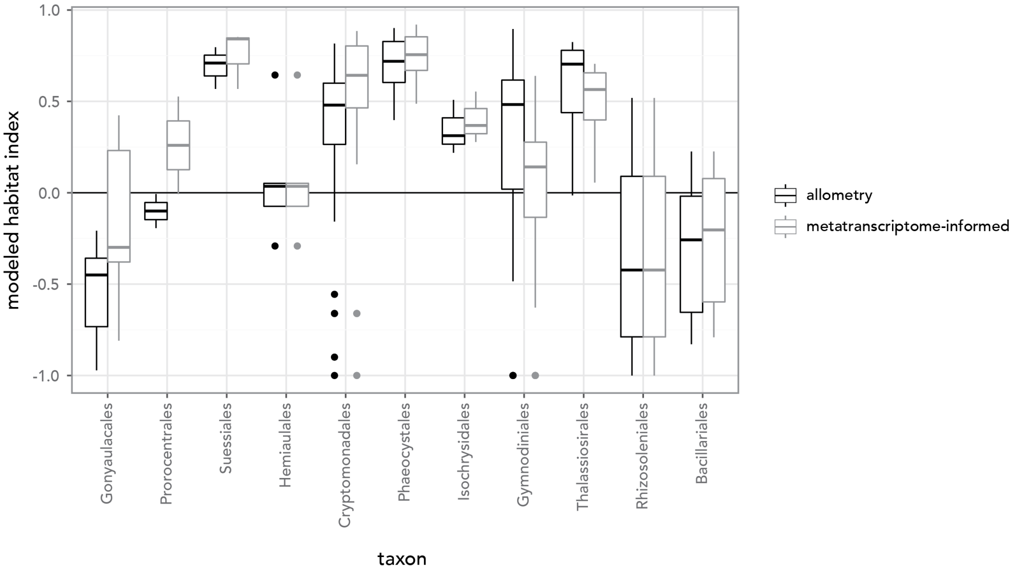


Supplementary Figure S12: Habitat suitability indices among observations with observed microscopic counts of at least 25% of the maximum observed value for the time series from 2000 to 2020 prior to metatranscriptomic observations.

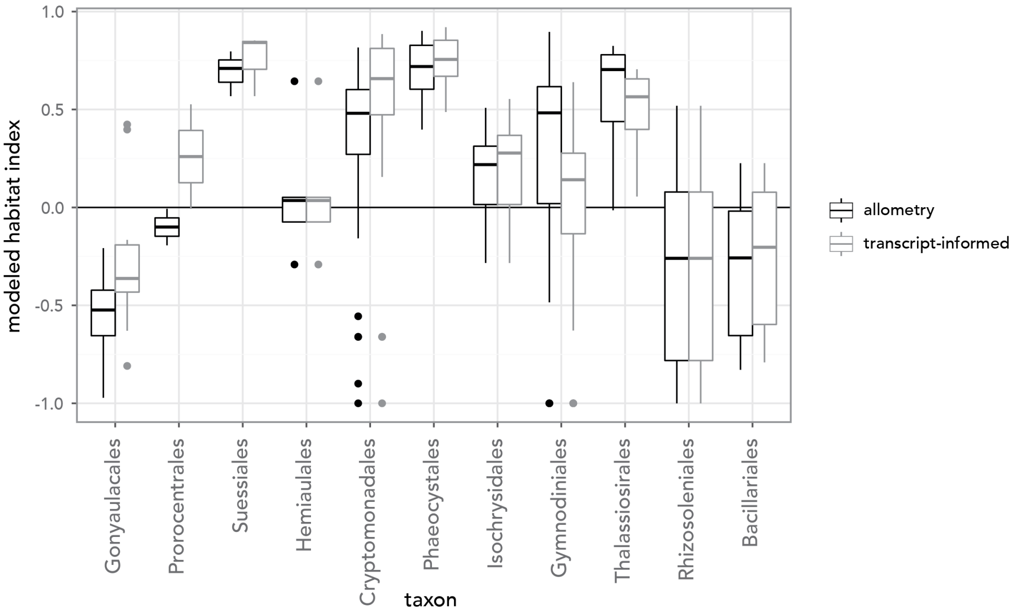


Supplementary Figure S13: Habitat suitability indices among observations with observed microscopic counts of at least 25% of the maximum observed value for the entire time series from 2000 to 2023.

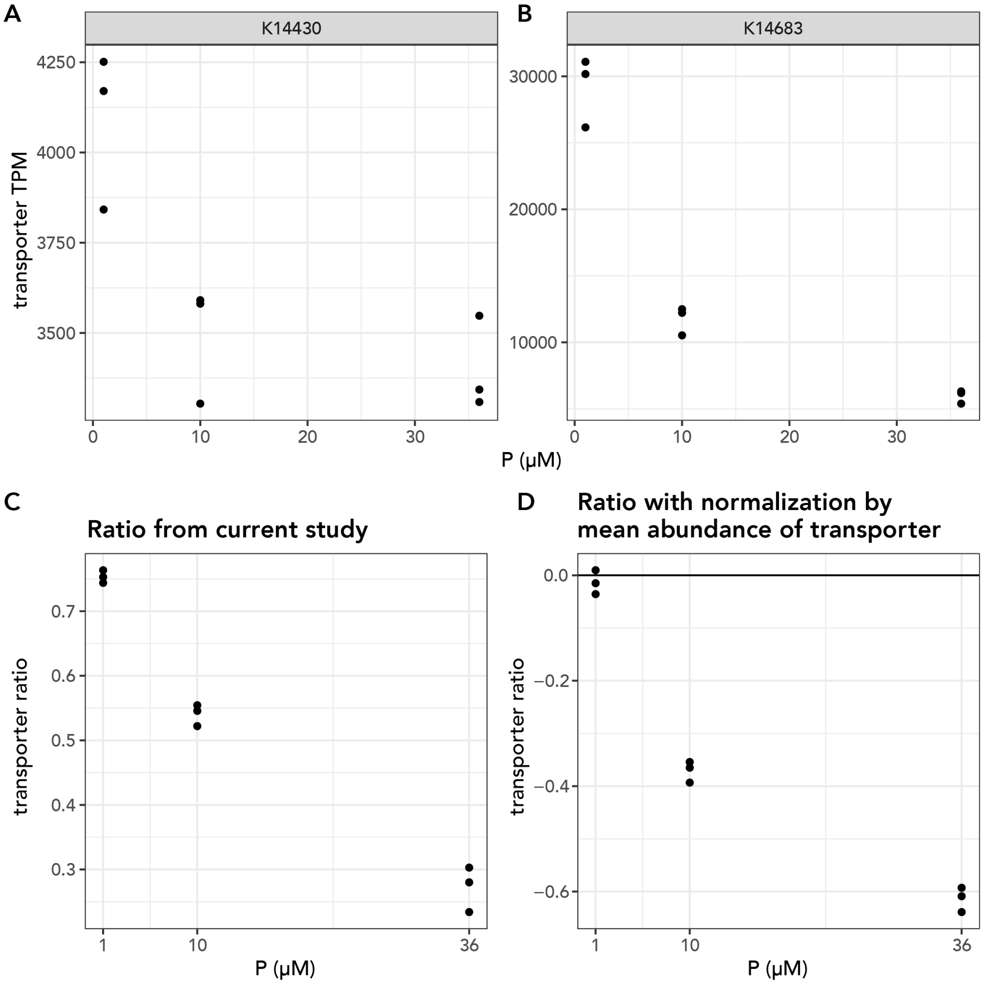


Supplementary Figure S14: Phosphate transporter abundances from laboratory transcriptome data from Shen et al. (2026). A: low-affinity phosphate transporter abundances with phosphate concentration (1, 10, or 36 $\mu$M. B: low-affinity phosphate transporter abundance with phosphate concentration. C: high-affinity to low-affinity transporter abundance ratio as presented in the current study. D: high-affinity to low-affinity transporter ratio when normalized to the different baseline expression levels of each transporter in the laboratory data.
